# Ageing preserves low-dimensional brain organisation while reshaping its dynamics during auditory recognition

**DOI:** 10.64898/2026.12.02.770832

**Authors:** E. Serra, L. Frausing, E. Risgard-Olsen, M.H. Andersen, M. Klarlund, G. Fernández-Rubio, P. Vuust, M. Rosso, L.M. Kringelbach, L. Bonetti

## Abstract

Ageing alters brain function, but how it reshapes the organisation of whole-brain activity during cognition remains unclear. Here, magnetoencephalography (MEG) is used to examine how age relates to neural activity patterns during auditory recognition and omission processing. MEG data from 84 younger and older adults are analysed as participants recognise previously memorised five-tone melodies and detect omissions at tone positions 2–5. BROAD-NESS, a principal component analysis-based framework, characterises the dimensionality, spatial organisation and temporal expression of dominant activity patterns. Both groups show low-dimensional organisation, but the distribution of explained variance differs: the leading component accounts for approximately 74% in young adults and 52% in older adults, while the second accounts for approximately 8% and 24%, respectively. Sample-size-matched analyses show higher effective dimensionality in cognitively healthy older than young adults. Exploratory analyses indicate a further increase among older adults whose Montreal Cognitive Assessment (MoCA) scores fall below the cut-off for possible cognitive impairment. Despite comparable behaviour, dominant patterns show age-related differences in spatial profiles and temporal expression. These findings suggest that low-dimensional organisation persists with age, while neural activity is redistributed across patterns. Effective dimensionality may also vary with cognitive functioning, offering a complementary perspective on functional reorganisation during cognition.

## Introduction

Ageing is characterised by considerable variability in the extent and nature of cognitive change. While some abilities decline with age, others remain relatively preserved, with substantial differences between individuals (Tucker-Drob et al., 2022). Yet, changes in cognitive performance do not necessarily reflect the underlying changes in brain function. Younger and older adults can achieve comparable behavioural outcomes while showing distinct patterns of neural activity, suggesting that cognitive functions may be supported by different neural configurations across the lifespan (Eyler et al., 2011; Grady, 2012). Understanding how these functional configurations change with ageing is therefore a central question in cognitive neuroscience.

Several theories have been proposed to explain age-related changes in neural activity. Neural dedifferentiation describes a loss of neural selectivity, with responses to different stimuli or cognitive tasks becoming less distinct with age, as observed in sensory regions such as the visual and auditory cortices (De Villers-Sidani et al., 2010; Guo et al., 2025; Koen & Rugg, 2019; Lalwani et al., 2019). Conversely, compensation theories propose that older adults recruit additional or alternative neural resources to support cognitive performance (Cabeza et al., 2018). Examples include the Posterior-Anterior Shift in Aging (PASA), characterised by reduced posterior and increased prefrontal activity (Davis et al., 2008), and the Hemispheric Asymmetry Reduction in Older Adults (HAROLD), which describes more bilateral prefrontal recruitment in older adults (Cabeza, 2002). At the network level, ageing has been associated with reduced functional segregation and increased connectivity between systems, including changes in the organisation of default mode, frontoparietal and attention networks (Chan et al., 2014). Finally, neural variability accounts consider how brain activity fluctuates over time and different instance sof a task, and how age-related changes in these fluctuations may reflect differences in neural reliability, information processing and the capacity to respond flexibly to cognitive demands (Garrett et al., 2013). A recent systematic review further highlights the broad range of neurophysiological alterations associated with healthy and pathological ageing, encompassing neural responses, oscillatory activity and functional connectivity (Fernández-Rubio et al., 2025).

These theories describe complementary aspects of neural ageing, including changes in neural selectivity, recruitment, connectivity and variability. However, they do not directly establish how ageing affects the dominant patterns of coordinated whole-brain activity during cognition. Understanding this organisation may therefore provide an additional perspective on age-related functional reconfiguration.

Brain function increasingly appears to depend on coordinated activity across neural populations. Large-scale neuronal recordings, particularly in animal models, have shown that the activity of hundreds or thousands of neurons can often be described by a much smaller number of latent dimensions. These capture patterns of collective activity that evolve over time and contribute to information processing (Cunningham & Yu, 2014; Saxena & Cunningham, 2019). Dimensionality-reduction techniques have been central to these findings, revealing properties of neural population activity that are not apparent at the level of individual neurons. Similar principles of organisation have emerged from human neuroimaging. Studies of spontaneous brain activity have identified recurring functional networks by examining regions whose activity fluctuates together over time (Damoiseaux et al., 2006). Cortical gradient approaches have further shown that similarities in connectivity between brain regions can be described along a small number of continuous dimensions, including a principal gradient extending from sensory and motor regions to higher-order association areas (Margulies et al., 2016).

Evidence for such low-dimensional organisation also extends to cognition. Studies of attention, working memory and decision-making have identified a limited repertoire of neural patterns whose spatial distribution and temporal expression vary with task demands (Shine et al., 2019; Song et al., 2023). For example, Song and colleagues (2023) identified four recurring whole-brain states where their expression changed across attentional and cognitive conditions. These findings suggest that diverse cognitive functions may be supported by the flexible recruitment of a limited number of neural configurations. At the same time, the patterns identified depend on the neural signals measured and the analytical approach used to characterise them. Investigating low-dimensional organisation with millisecond-resolution measures such as MEG can therefore provide a complementary view of how neural patterns unfold during cognition. Nevertheless, how the organizations of these processes changes with ageing, and how they are organised at millisecond timescales, remains poorly understood.

Building on this evidence, the recently proposed Low-Dimensional Hypothesis of cognition suggests that complex cognitive functions emerge from the coordinated activity of a limited number of latent neural processes (Bonetti et al., 2026). According to this perspective, much of the variation in brain activity can be captured by a small number of dimensions, where their recruitment and interactions change according to cognitive demands. Cognitive flexibility may therefore arise from the reconfiguration of these processes, allowing a limited set of neural patterns to support diverse cognitive functions. Within this framework, latent neural processes refer to coordinated patterns of neural activity that may contribute to cognitive functions. These processes may be reflected in distributed spatiotemporal activity patterns, which can be approximated using dimensionality-reduction techniques such as principal component analysis (PCA).

This framework also offers a perspective on functional changes in ageing. While existing theories describe changes in neural selectivity, recruitment and connectivity, the Low-Dimensional Hypothesis provides a way to consider how these alterations may be expressed in the number and spatiotemporal organisation of latent neural processes. Applying this framework to ageing raises the possibility that the overall low-dimensional organisation of brain activity remains observable across age groups, while the relative contributions, spatial configurations and temporal expression of its dominant patterns change. Similar cognitive functions may therefore be supported by different configurations of coordinated neural activity across the lifespan.

Auditory recognition provides a useful setting for investigating multiple cognitive functions within a single task. Recognising a previously memorised sequence involves auditory perception, attention, memory and decision-making, as incoming information is compared with a learned representation (Altenmüller et al., 2014; Bonetti, Brattico, et al., 2024; Rauschecker, 2014). Recent neurophysiological investigations have further shown that the processing of temporally structured sequences engages distributed neural systems supporting memory and prediction, including both modality-specific and shared activity patterns across auditory and visual recognition (Bonetti, Fernández-Rubio, et al., 2025). Moreover, the neural organisation of auditory memory encoding varies with musical complexity, as greater recruitment of memory-related regions is observed during the encoding of more complex sequences (Fernández-Rubio, Bonetti, et al., 2026). In addition, previous studies of musical sequence recognition have identified age-related differences in neural recruitment despite relatively preserved behavioural performance (Bonetti, Fernández-Rubio, Lumaca, et al., 2024). Related studies have also documented age-related differences in auditory memory and recognition, including changes in electrophysiological responses during auditory discrimination (Costa et al., 2025) and the influence of memory abilities on the recognition of auditory sequences (Bonetti, Fernández-Rubio, et al., 2025).

The omission of expected sounds provides a further opportunity to investigate these processes. In many auditory-deviance paradigms, an unexpected sound is presented among more frequent standard sounds (Näätänen et al., 2007). Neural responses to such deviant sounds may reflect both violated expectations and responses to the acoustic properties of the presented sound (Ishida et al., 2024; Korka et al., 2022). In contrast, omitting an expected tone creates a deviation without introducing an additional auditory event, allowing internally generated expectations to be examined with reduced contributions from stimulus-driven responses (Bendixen et al., 2012). Presenting omissions at different positions within a familiar sequence further allows neural responses to be examined as expectations develop throughout recognition.

The present study investigated the large-scale functional organisation of brain activity during auditory recognition in younger and older adults. Participants memorised five-tone melodies and subsequently distinguished previously memorised (M) intact sequences from variants containing omissions (O) at different positions. Using MEG and the recently developed *BROADband Network Estimation via Source Separation* (BROAD-NESS) analytical pipeline from the NESS framework (Bonetti, Fernández-Rubio, et al., 2025; Rosso et al., 2025), we characterised the dimensional structure, spatial distribution and temporal expression of dominant whole-brain activity patterns across experimental conditions. We investigated whether low-dimensional organisation was observable in both age groups and whether ageing was associated with changes in the number of effective brain networks engaged in the task, in the distribution of explained variance, and in the spatiotemporal expression of their dominant patterns. Furthermore, we examined how these patterns responded to omissions at different positions within previously memorised auditory sequences, thereby characterising their temporal dynamics during the processing of violated auditory expectations.

## Materials and methods

### Participants

The study included 84 participants recruited in Denmark: 49 healthy young adults (16 males; mean age ± SD: 22.63 ± 2.51 years) and 35 older adults (15 males; 69.80 ± 6.51 years). Participants had no reported clinical diagnosis of cognitive impairment at recruitment. Most participants were Danish (n = 68), had completed at least upper secondary education and reported an annual household income below DKK 400,000 (∼ USD 60,000).

Auditory thresholds were assessed at 250 and 500 Hz using computer-based pure-tone audiometry, covering the frequency range of the musical stimuli. Measurements were available for 75 participants, with missing data from nine participants, predominantly young adults. Most participants had thresholds below 15 dB HL (decibels Hearing Level) at both frequencies. Mean thresholds at 250 and 500 Hz were 11.5 and 3.8 dB HL in young adults, and 15.4 and 14.1 dB HL in older adults, respectively. These values were below the British Society of Audiology’s threshold for moderate hearing loss (41–70 dB HL) (British Society of Audiology, 2018).

The study was approved by the Committee on Health Research Ethics for the Central Denmark Region (Komité I; approval no. 104105) and conducted in accordance with the Declaration of Helsinki. All participants provided informed consent before taking part.

### Experimental stimuli and design

An auditory recognition paradigm was used to investigate neural responses to previously memorised melodies and omitted sounds during magnetoencephalography (MEG) recordings **(*Figure 1*)**. Structural magnetic resonance imaging (MRI) scans were recorded in a separate session (*Figure 1a*). The experiment consisted of three phases: encoding, retention and recognition.

**Figure 1.**
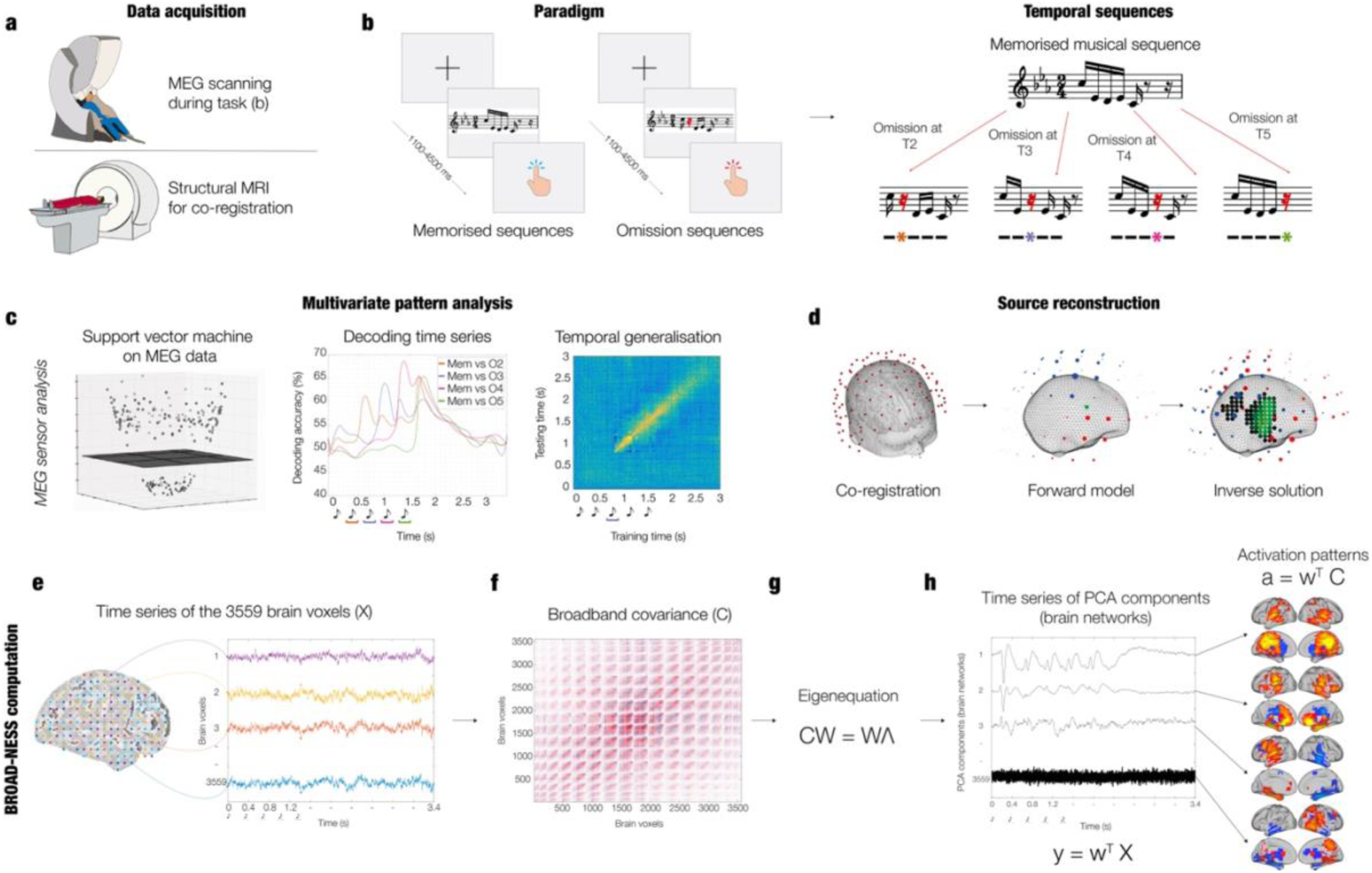
Study design and analysis overview. **a** – The brain activity of 84 volunteers was recorded using magnetoencephalography (MEG) while they performed a delayed same-different auditory recognition task. Structural magnetic resonance imaging (MRI) data were acquired in a separate session. **b** – Recognition of memorised (M) five-tone sequences and variants systematically omitting the tone at positions 2-5 (O). Button press responses were collected for accuracy and reaction time measures. **c** – Multivariate pattern analysis and temporal generalization were performed separately for each contrast between M and O sequences using a support vector machine classifier on MEG sensor-level data. **d** – Source reconstruction analyses were conducted to localize the neural sources underlying the observed MEG activity. MEG data were first co-registered to individual anatomical MRI scans or, when unavailable, to a template MRI. Forward models were then computed using a single shell approach on an 8-mm source grid, followed by estimation of source-level activity using a beamforming inverse solution. **e** - Source reconstruction produced time-resolved activity estimates for 3,559 brain voxels. **f** - The covariance matrix (C) was computed from broadband voxel activity. **g** - Principal component analysis (PCA) decomposed the covariance matrix into orthogonal network components, with eigenvalues indicating their explained variance. **h** - Spatial filters were applied to derive network time series and their corresponding voxel-wise spatial activation patterns.

During *encoding*, participants memorised three distinct five-tone melodies, each presented seven times (21 trials in total). This was followed by a two-minute *retention* period, during which a fixation cross was displayed on the screen. Participants then completed three *recognition* tasks involving different experimental manipulations, presented in randomised order. The present study focused on the omission recognition task.

During *recognition*, participants heard either an intact memorised melody (M) or a variant (O) in which the second, third, fourth or fifth tone was omitted (T2–T5). This yielded 15 distinct stimuli (three M and 12 O sequences), each presented seven times in randomised order, for a total of 105 trials (21 per condition).

Each trial began with a 1-s counter followed by a 0.5-s fixation cross and presentation of the auditory stimulus (*Figure 1b*). Participants indicated whether the melody was M or O by pressing button 1 or 4, respectively. Responses were collected within a 4-s window, followed by a 1.5-s inter-trial interval. Recognition accuracy and reaction times were recorded.

### Data acquisition

MEG data were acquired using a 306-channel Elekta Neuromag TRIUX system (Elekta Neuromag, Helsinki, Finland) in a magnetically shielded room at Aarhus University Hospital, Denmark. Recordings were sampled at 1000 Hz with an online analogue filter of 0.1–330 Hz. Head shape, four Head Position Indicator (HPI) coils and three anatomical fiducial points (nasion and bilateral preauricular points) were digitised using a Polhemus Fastrak 3D digitiser (Colchester, VT, USA) for subsequent co-registration with structural MRI data. Head position was continuously monitored using the HPI coils, while cardiac and ocular activity were recorded using electrocardiography (ECG) and electrooculography (EOG), respectively, to identify physiological artefacts.

Structural MRI data were acquired on a 3-T Siemens scanner at Aarhus University Hospital. T1-weighted images were obtained using an MP2RAGE sequence with 1 × 1 × 1 mm³ spatial resolution (echo time = 2.61 ms; repetition time = 2,300 ms; reconstructed matrix = 256 × 256; echo spacing = 7.6 ms; bandwidth = 290 Hz/Px). MEG and MRI recordings were acquired on separate days.

### Behavioural analysis

Behavioural performance was assessed using recognition accuracy and reaction time (RT) across M and O (T2–T5) conditions. Accuracy was defined as the number of correct responses per condition (maximum = 21), while mean RT was calculated across all trials in which a response was made, irrespective of accuracy. All recorded RTs fell between 100 and 4200 ms. Accuracy and RT were analysed separately using mixed-design ANOVAs, with condition (M, T2–T5) as a within-participant factor and group (healthy younger versus older adults) as a between-participant factor. Greenhouse–Geisser correction was applied where appropriate, and effect sizes were reported as partial η². Significant condition effects were followed by paired, two-sided comparisons between M and each O condition, with Bonferroni correction across the four contrasts. Pairwise effect sizes were reported as Cohen’s d_z_, calculated as the mean within-participant difference divided by the standard deviation of the difference scores, alongside 95% confidence intervals for the mean differences.

### MEG data pre-processing

Raw MEG data from 204 planar gradiometers and 102 magnetometers were pre-processed using MaxFilter to reduce external interference (Taulu & Simola, 2006). Signal space separation (SSS) was applied with a correlation limit of 0.98, and data were downsampled from 1,000 to 250 Hz. Head movements were corrected using continuous head-position information from the HPI coils, with a step size of 10 ms.

Following conversion to Statistical Parametric Mapping (SPM) format, further processing was performed in MATLAB (MathWorks, Natick, MA, USA) using the Oxford Centre for Human Brain Activity Software Library (OSL; Woolrich et al., 2011), incorporating functions from FieldTrip (Oostenveld et al., 2011), FSL (M. W. Woolrich et al., 2009) and SPM (Penny et al., 2011), alongside in-house code (LBPD; https://github.com/leonardob92/LBPD-1.0.git). Continuous recordings were visually inspected using OSLview, and segments containing large artefacts were removed (<0.1% of the data). Independent component analysis (ICA) was then used to identify and remove components associated with ocular and cardiac activity (2–6 components per participant; Mantini et al., 2011).

The cleaned data were epoched around auditory stimulus onset during recognition, yielding 105 trials per participant: 21 M trials and 84 O trials (21 per omission position). Each epoch extended from −100 to 3,400 ms relative to stimulus onset, including a 100-ms pre-stimulus baseline.

### Multivariate Pattern Analysis (MVPA) decoding and temporal generalization

Multivariate pattern analysis (MVPA) was performed on sensor-level MEG data to identify neural differences between M and T2-T5 (*Figure 1c*). For each contrast, a support vector machine (SVM) classifier was evaluated using five-fold cross-validation. Temporal generalisation was assessed by training the classifier at each time point and testing it across all other time points. Decoding accuracy was compared against the 50% chance level using permutation testing, and temporal generalisation effects were expressed as t-statistics for each training–testing time-point pair. Statistical maps were thresholded at t > 2.6 (p < .01), with multiple comparisons assessed using 1,000 Monte Carlo simulations.

### MEG source reconstruction

MEG source reconstruction was performed using a beamforming approach (M. X. Huang et al., 1999; M. X. Huang et al., 2004; Luckhoo et al., 2014), implemented using in-house code and functions from OSL, SPM and FieldTrip. The procedure involved MEG–MRI co-registration, forward-model estimation and computation of the inverse solution (*Figure 1d*).

Individual T1-weighted MRI scans were aligned to the Montreal Neurological Institute (MNI) template using an affine transformation and co-registered with MEG data using the digitised head shape and three anatomical fiducial points. For participants without individual MRI scans (n = 4), the MNI152-T1 template was used.

Forward models were computed from magnetometer data using the single-shell method (Nolte, 2003) and an 8-mm source grid comprising 3,559 dipoles distributed across the brain. The inverse solution was estimated using beamforming, with weights calculated from broadband magnetometer data across the full epoch using covariance z-normalisation. To resolve the sign ambiguity of source estimates, voxel-wise polarity was standardised using the group-level N100 response. Voxels with a positive mean amplitude during the N100 interval were sign-inverted, and the resulting polarity factors were applied consistently across all participants and conditions.

### BROADband Network Estimation via Source Separation (BROAD-NESS)

BROAD-NESS was applied to source-reconstructed MEG data to characterise the large-scale organisation of neural activity across M and O conditions (Bonetti, Fernández-Rubio, et al., 2025). BROAD-NESS uses Principal Component Analysis (PCA) to identify spatially distributed patterns of temporally covarying source activity without predefined regions of interest. Each component is characterised by its spatial distribution, temporal expression and explained variance.

PCA was performed independently for the full sample (n = 84), healthy young adults (n = 49) and the healthy older adult group (n = 35). For each group, the analysis included activity from 3,559 voxels across five experimental conditions, spanning −0.100 to 3.400 s (876 time points; *Figure 1e*). Source activity was averaged across participants within each group and subsequently across conditions. PCA was then applied to the resulting time × voxel matrix after mean-centring each voxel time series.

The covariance matrix was decomposed according to:

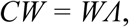

where *C* denotes the covariance matrix, *W* contains the eigenvectors defining the component weights, and *Λ* contains the corresponding eigenvalues reflecting the variance explained by each component (*Figure 1f*). The resulting orthogonal components were ordered by decreasing explained variance (*Figure 1g*). Component weights represented the contribution of each voxel to the corresponding spatial pattern, with polarity standardised according to the procedure described above.

To recover the temporal expression of each component, the resulting spatial weights were projected onto the original source data:

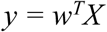

where *w* represents the component weights, *X* the source-level data, and *y* the resulting activation time series. Projection was performed separately for each participant and experimental condition. Thus, averaging was used only to estimate the spatial components, while participant- and condition-specific temporal information was retained for subsequent comparisons.

As PCA was performed independently for the full sample, healthy young adults and healthy older adults, each analysis produced a population-specific component solution. Components occupying the same ordinal position across groups were therefore not assumed to be spatially homologous. Accordingly, condition effects were characterised within each group and were not interpreted as formal between-group comparisons.

### Explained variance and component dimensionality

Principal components were ranked according to their explained variance, with the first 20 visualised to characterise the variance distribution. Effective dimensionality (ED) was calculated across the full component spectrum as:

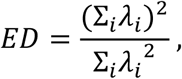

Where λ_i_ represents the variance explained by component *i*. ED provides a summary of the dimensional structure of the PCA solution, with lower values indicating that variance is concentrated within fewer components and higher values indicating a broader distribution across components. The value is directly interpretable as the number of components to retain for describing the effective dimensionality of a system (Del Giudice, 2021).

The observed component spectrum was additionally evaluated using Monte Carlo simulations (MCS) as an exploratory reference. Across 100 permutations, voxel time series were temporally shuffled and PCA was recomputed. The maximum explained variance across randomised solutions defined an exploratory threshold, with observed components exceeding this value considered above the temporal-randomisation reference. Effective dimensionality (ED), calculated from the full eigenspectrum, was used as the primary measure for characterising and comparing the dimensionality of brain organisation.

### Population effects on explained variance

To further characterise variation in the PCA eigenspectrum, an exploratory analysis was conducted using the Montreal Cognitive Assessment (MoCA) scores available for the older participants. Although none of these participants had a reported clinical diagnosis of cognitive impairment at recruitment, 10 of the 35 older adults scored below the study-specific, education-adjusted MoCA cut-off of 26 out of 30 (mean = 22.60; SD = 1.96; range = 19–25), indicating cognitive performance consistent with potential mild cognitive impairment (MCI) (Nasreddine et al., 2005). For this exploratory analysis, the older group was therefore subdivided into participants scoring above (n = 25) and below (n = 10) the MoCA cut-off. Separate PCA decompositions were subsequently estimated for the full sample (n = 84), healthy young adults (n = 49), older adults scoring above the MoCA cut-off (n = 25), and older adults scoring below the cut-off (n = 10).

Given the unequal sample sizes across these groups, additional analyses were performed to determine whether differences in eigenspectra were influenced by the number of participants contributing to the decomposition. PCA was first evaluated using samples of 25 participants, matching the size of the healthy older group, and subsequently using samples of 10 participants, matching the smallest subgroup. For the 10-participant analysis, participants were randomly sampled from the larger groups and PCA was recomputed across 100 iterations to assess the stability of the eigenspectrum. This approach allowed population-related differences in PCA structure to be evaluated while accounting for potential effects of unequal sample size.

## Results

### Behavioural results

Recognition accuracy varied significantly across conditions (F(4, 328) = 15.18, p < .001, η²p = .156), but showed no significant overall difference between groups (F(1, 82) = 2.42, p = .124) or group × condition interaction (F(4, 328) = 2.32, p = .082; ***Figure 2a***, ***Table 1***). Post-hoc comparisons revealed that participants recognised M sequences more accurately than T2 omissions, with a mean difference of 3.79 correct responses (95% CI [2.34, 5.23], t(83) = 5.20, Bonferroni-adjusted p < .001, dz = .568). No significant differences were observed for T3–T5 after correction **(*Table 2*)**.

**Figure 2.**
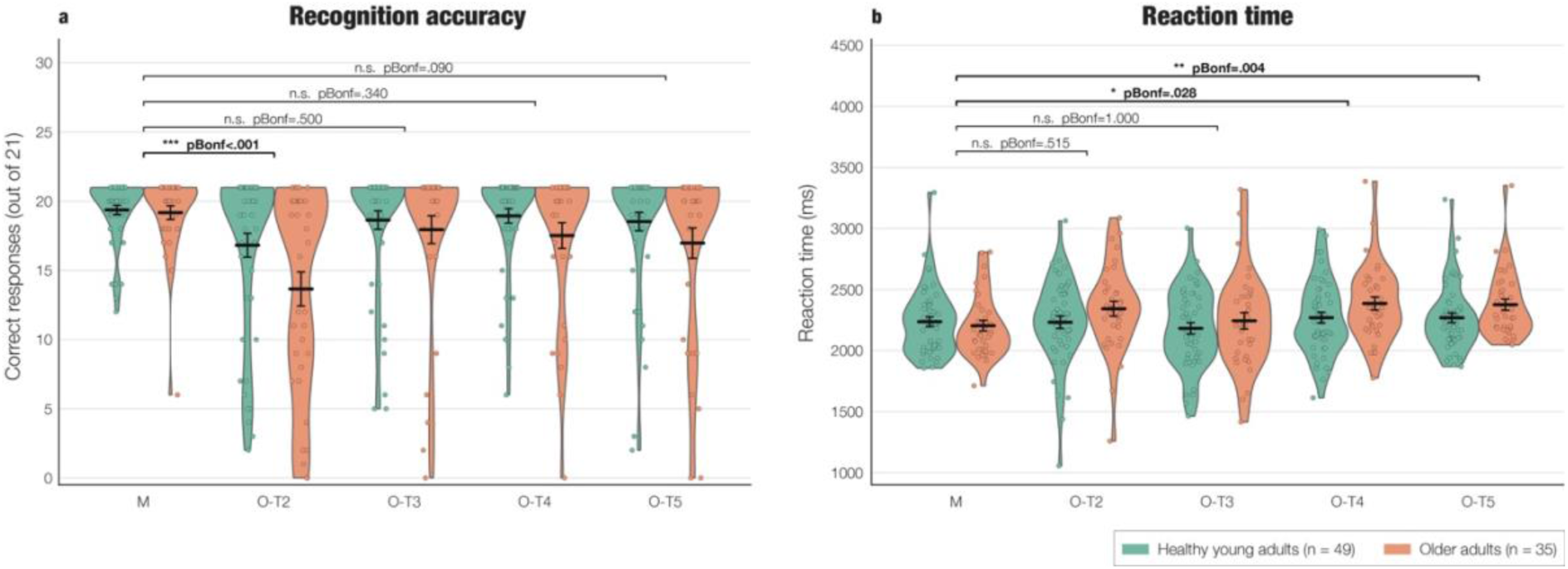
Behavioural performance across groups during recognition phase. Distributions of (a) recognition accuracy, expressed as the number of correct responses across 21 trials, and (b) mean reaction time (RT) are shown for healthy young adults (green; n = 49) and the combined older group (orange; n = 35; including 25 participants scoring above and 10 scoring below the study-specific MoCA cut-off) across M and O conditions (T2–T5). Individual points represent participant-level values, while black markers and error bars indicate the mean and standard error of the mean (SEM), respectively. Brackets denote paired, two-sided comparisons between M and each O condition, with Bonferroni correction across the four contrasts for each behavioural measure. Omnibus effects of group, condition, and their interaction were assessed using mixed ANOVAs and are reported in the text. For panel (b), RTs were averaged across responded trials with values between 100 and 4200 ms, irrespective of response accuracy.

**Table 1.** Behavioural performance during the recognition phase.

|  | **Effect** | ***F* (df)** | ***p*** | **Partial η<sup>2</sup>** | **95% CI** |
|---|---|---|---|---|---|
| **Recognition accuracy** | Condition | 15.18 (4, 328) | **< .001** | .156 | [.085, .222] |
|  | Group | 2.42 (1, 82) | .124 | .029 | — |
|  | Group × Condition | 2.32 (4, 328) | .082 | .028 | — |
| **Reaction time** | Condition | 5.81 (4, 328) | **.0014** | .066 | [.017, .115] |
|  | Group | 1.55 (1, 82) | .217 | .019 | — |
|  | Group × Condition | 2.16 (4, 328) | .101 | .026 | — |

*Note.* Mixed ANOVA results for recognition accuracy and reaction time, examining the main effects of participant group and condition and their interaction. Reported statistics include *F* values, corrected *p* values, partial η<sup>2</sup>, and 95% confidence intervals.

**Table 2.** Significant post-hoc comparisons.

| **Outcome** | **Contrast** | **Mean difference** | ***t*(83)** | ***p*adj** | ***d*z** | **95% CI** |
|---|---|---|---|---|---|---|
| **Accuracy** | M − T2 | 3.79 responses | 5.20 | **< .001** | .568 | [2.34, 5.23] |
| **Reaction time** | M − T4 | −95.28 ms | −2.77 | **.0275** | −.302 | [−163.65, −26.91] |
| **Reaction time** | M − T5 | −90.23 ms | −3.44 | **.0037** | −.375 | [−142.46, −38.00] |

*Note.* Paired comparisons between M and O conditions for recognition accuracy and reaction time. Bonferroni correction was applied to *p* values across the four M-versus-O contrasts. Only comparisons remaining significant after correction are reported.

A similar pattern emerged for reaction times, which differed significantly across conditions (F(4, 328) = 5.81, p = .0014, η²p = .066), without significant effects of group (F(1, 82) = 1.55, p = .217) or group × condition interaction (F(4, 328) = 2.16, p = .101; *Figure 2b, Table 1*). Compared with M sequences, responses were slower by an average of 95.28 ms for T4 omissions (95% CI [26.91, 163.65], t(83) = 2.77, Bonferroni-adjusted p = .0275, dz = .302) and 90.23 ms for T5 omissions (95% CI [38.00, 142.46], t(83) = 3.44, adjusted p = .0037, dz = .375). No significant differences were observed for T2 or T3 after correction (*Table 2*) (see Supplementary ***Figure S1*** for the subgroup breakdown).

### Multivariate Pattern Analysis (MVPA) decoding

MVPA decoding revealed significant and reliable differences in neural activity between M and T2-T5 conditions, confirming that the experimental manipulation produced distinguishable neural response patterns **(*Figure 3*)**. Above-chance decoding was observed across all four contrasts. The strength and temporal extent of the effects varied across conditions: decoding appeared more restricted for T2 and more pronounced, with broader generalisation across time, for T3–T5, particularly T4 and T5.

**Figure 3.**
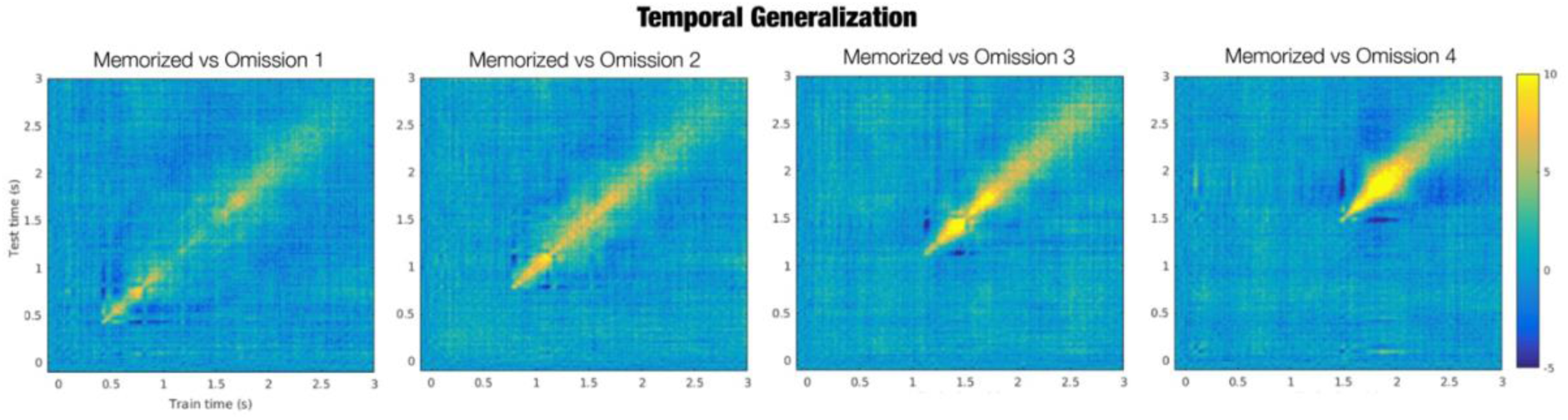
Temporal generalisation of MVPA decoding between memorised and omission sequences. Temporal generalisation matrices show support vector machine (SVM) decoding for pairwise contrasts between M and O conditions (T2–T5). Classifiers were trained at each time point (x-axis) and tested across all time points (y-axis). The colour scale represents t-statistics for decoding performance relative to the 50% chance level, with warmer colours indicating stronger above-chance discrimination between conditions. Extended off-diagonal effects indicate that discriminative neural patterns generalised across different training and testing time points.

### BROADband Network Estimation via Source Separation (BROAD-NESS)

#### Whole-sample spatial and temporal profiles of dominant BROAD-NESS components

BROAD-NESS revealed a strongly concentrated explained-variance structure across the full sample **(*Figure 4*)**. The eigenspectrum was strongly concentrated in the leading components, with an effective dimensionality of 1.90. Six components exceeded the exploratory threshold derived from temporally randomised data. The first three components were here shown for spatial and temporal characterisation, together capturing the dominant patterns of activity and 90.18% of the variance.

**Figure 4.**
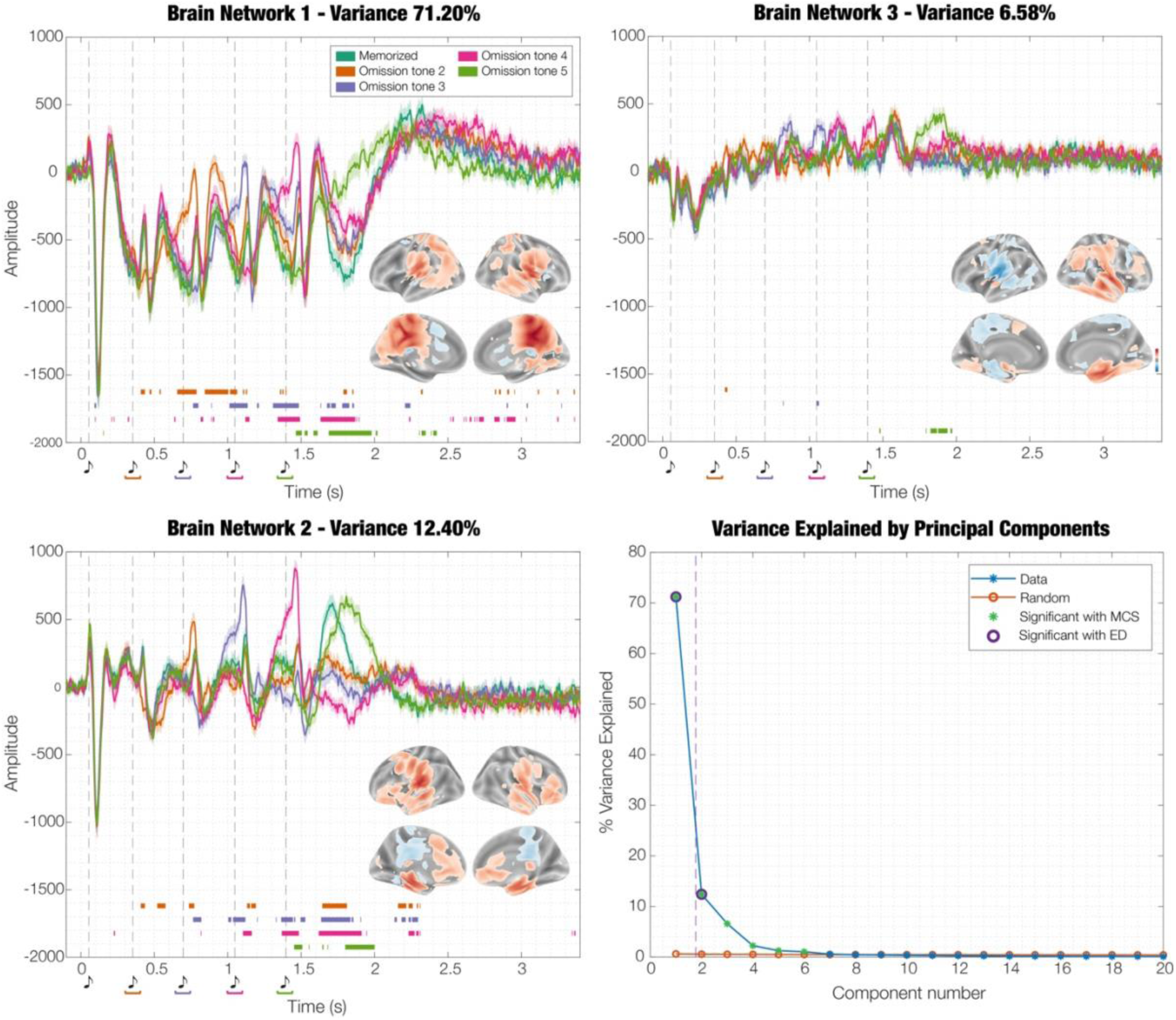
BROAD-NESS-derived components and explained variance across the full sample. Time series of the first three PCA-derived components are shown across M and O conditions (T2–T5), accounting for 71.20%, 12.40%, and 6.58% of the variance, respectively. Shaded areas represent the SEM across participants, and the corresponding spatial activation patterns illustrate the source-level topography of each component. M was compared separately with each O condition, at each of the 876 time points, using paired, two-sided t-tests. Benjamini–Hochberg false-discovery-rate (BH-FDR) correction was applied separately across time within each component–contrast series (12 correction families of 876 tests). Coloured horizontal markers indicate samples that remained significant at BH-adjusted q<.05 for the corresponding omission contrast. The bottom-right panel shows the eigenspectrum across principal components, together with component dimensionality estimated using Monte Carlo simulations (MCS) and effective dimensionality (ED).

Component 1 accounted for 71.20% of the variance and showed prominent bilateral auditory and temporal contributions. Its temporal profile was characterised by pronounced responses to successive tones, followed by slower modulation during the later stages of the sequence. Component 2 explained 12.40% of the variance and exhibited a more distributed spatial configuration, with greater condition-dependent temporal modulation. Component 3 accounted for the remaining 6.58% and showed lower-amplitude temporal responses, with significant differences between M and O sequences at selected time points.

Temporal comparisons revealed significant differences between M and O sequences across all four O conditions, with the most sustained effects occurring in Components 1 and 2 (*Figure 4,* ***Table 3***). Component 1 showed greater amplitudes for O sequences during the longest significant intervals, primarily around the omitted tones and subsequent portions of the sequence. Significant differences extended from 0.656 to 1.064 s for T2, across multiple intervals between approximately 0.76 and 2.24 s for T3, and between 1.34 and 2.96 s for T4. The T5 contrast showed a sustained interval between 1.688 and 1.980 s, with the strongest peak effect across Component 1 contrasts (t(83) = −8.47, BH-adjusted q = 6.52 × 10⁻¹⁰).

**Table 3.** Temporal differences between previously memorised and omission conditions across the first three BROAD-NESS components in the full sample (n = 84).

| **Component (variance)** | **Contrast** | **Significant samples; runs** | **Sustained intervals (≥40 ms)** | **Direction in longest run** | **Peak t (df)** | **Raw p** | **BH q** |
|---|---|---|---|---|---|---|---|
| PC1 (71.20%) | M − T2 | 163; 31 | 0.656–0.788 s (34 samples)<br>*0.844–1.004 s (41 samples)*<br>1.016–1.064 s (13 samples) | M < *O* | -6.19 (83) | 2.23×10<sup>-8</sup> | 9.30×10<sup>-7</sup> |
| PC1 (71.20%) | M − T3 | 154; 20 | 0.764–0.800 s (10 samples)<br>1.012–1.136 s (32 samples)<br>*1.308–1.484 s (45 samples)*<br>1.780–1.828 s (13 samples)<br>2.208–2.244 s (10 samples) | M < *O* | -4.44 (83) | 2.78×10<sup>-5</sup> | 8.70×10<sup>-4</sup> |
| PC1 (71.20%) | M − T4 | 205; 36 | 1.340–1.492 s (39 samples)<br>*1.632–1.868 s (60 samples)*<br>2.816–2.852 s (10 samples)<br>2.900–2.960 s (16 samples) | M < *O* | -5.46 (83) | 4.95×10<sup>-7</sup> | 1.31×10<sup>-5</sup> |
| PC1 (71.20%) | M − T5 | 126; 12 | 1.464–1.504 s (11 samples)<br>*1.688–1.980 s (74 samples)* | M < *O* | -8.47 (83) | 7.44×10<sup>-13</sup> | 6.52×10<sup>-10</sup> |
| PC2 (12.40%) | M − T2 | 122; 13 | 0.520–0.576 s (15 samples)<br>0.736–0.772 s (10 samples)<br>*1.644–1.812 s (43 samples)*<br>2.160–2.216 s (15 samples) | *M* > O | 6.75 (83) | 1.91×10<sup>-9</sup> | 8.36×10<sup>-7</sup> |
| PC2 (12.40%) | M − T3 | 169; 18 | 0.764–0.820 s (15 samples)<br>1.036–1.120 s (22 samples)<br>1.364–1.444 s (21 samples)<br>*1.636–1.836 s (51 samples)*<br>2.256–2.296 s (11 samples) | *M* > O | 6.58 (83) | 3.93×10<sup>-9</sup> | 6.88×10<sup>-7</sup> |
| PC2 (12.40%) | M − T4 | 154; 15 | 1.104–1.164 s (16 samples)<br>1.368–1.484 s (30 samples)<br>*1.620–1.912 s (74 samples)*<br>2.232–2.272 s (11 samples) | *M* > O | 8.68 (83) | 2.87×10<sup>-13</sup> | 5.02×10<sup>-11</sup> |
| PC2 (12.40%) | M − T5 | 77; 9 | 1.452–1.508 s (15 samples)<br>*1.800–2.000 s (51 samples)* | M < *O* | -6.03 (83) | 4.35×10<sup>-8</sup> | 1.04×10<sup>-5</sup> |
| PC3 (6.58%) | M − T2 | 5; 1 | NA | M < *O* | -4.96 (83) | 3.67×10<sup>-6</sup> | 0.003 |
| PC3 (6.58%) | M − T3 | 9; 4 | NA | M < *O* | -4.11 (83) | 9.21×10<sup>-5</sup> | 0.028 |
| PC3 (6.58%) | M − T4 | 0; 0 | NA | — | — | — | — |
| PC3 (6.58%) | M − T5 | 38; 5 | 1.824–1.868 s (12 samples)<br>*1.876–1.940 s (17 samples)* | M < *O* | -5.26 (83) | 1.11×10<sup>-6</sup> | 7.57×10<sup>-4</sup> |

*Note.* Paired, two-sided comparisons between M condition and each O condition (T2–T5) were performed independently at each time point. Significant samples and contiguous runs are reported following Benjamini–Hochberg false discovery rate (BH-FDR) correction across the 876 time points within each contrast. Sustained intervals denote significant runs lasting ≥40 ms, while the direction and peak t-statistic refer to the longest significant run. Raw p values and BH-adjusted q values are reported for the peak effect. The ≥40-ms cutoff was used for descriptive summarisation only.

Component 2 also differentiated M and O sequences across all conditions, although the direction of these differences varied. M sequences showed greater amplitudes for T2–T4 during the longest significant intervals, with prominent effects between approximately 1.64 and 1.91 s. The strongest effect occurred for T4 (t(83) = 8.68, BH-adjusted q = 5.02 × 10⁻¹¹). Conversely, T5 omissions showed greater amplitudes between 1.800 and 2.000 s. Component 3 showed fewer significant differences, with brief effects for T2 and T3, no significant differences for T4, and sustained effects for T5 between 1.824 and 1.940 s. Overall, the first two components captured most of the omission-related temporal differences, while the third showed more limited condition-dependent modulation.

#### Whole-sample spatial and temporal profiles across groups

To examine age-related differences in the temporal expression of the dominant components, the spatial patterns derived from the whole-sample decomposition were projected onto the recordings of young and older adults across all five experimental conditions **(*Figure 5*)**. Component 1 showed broadly similar temporal profiles in both groups, with pronounced responses to successive tones followed by slower modulation during the later stages of the sequence. Young adults generally showed slightly greater positive amplitudes during these later stages, although the extent of these differences varied across conditions.

**Figure 5.**
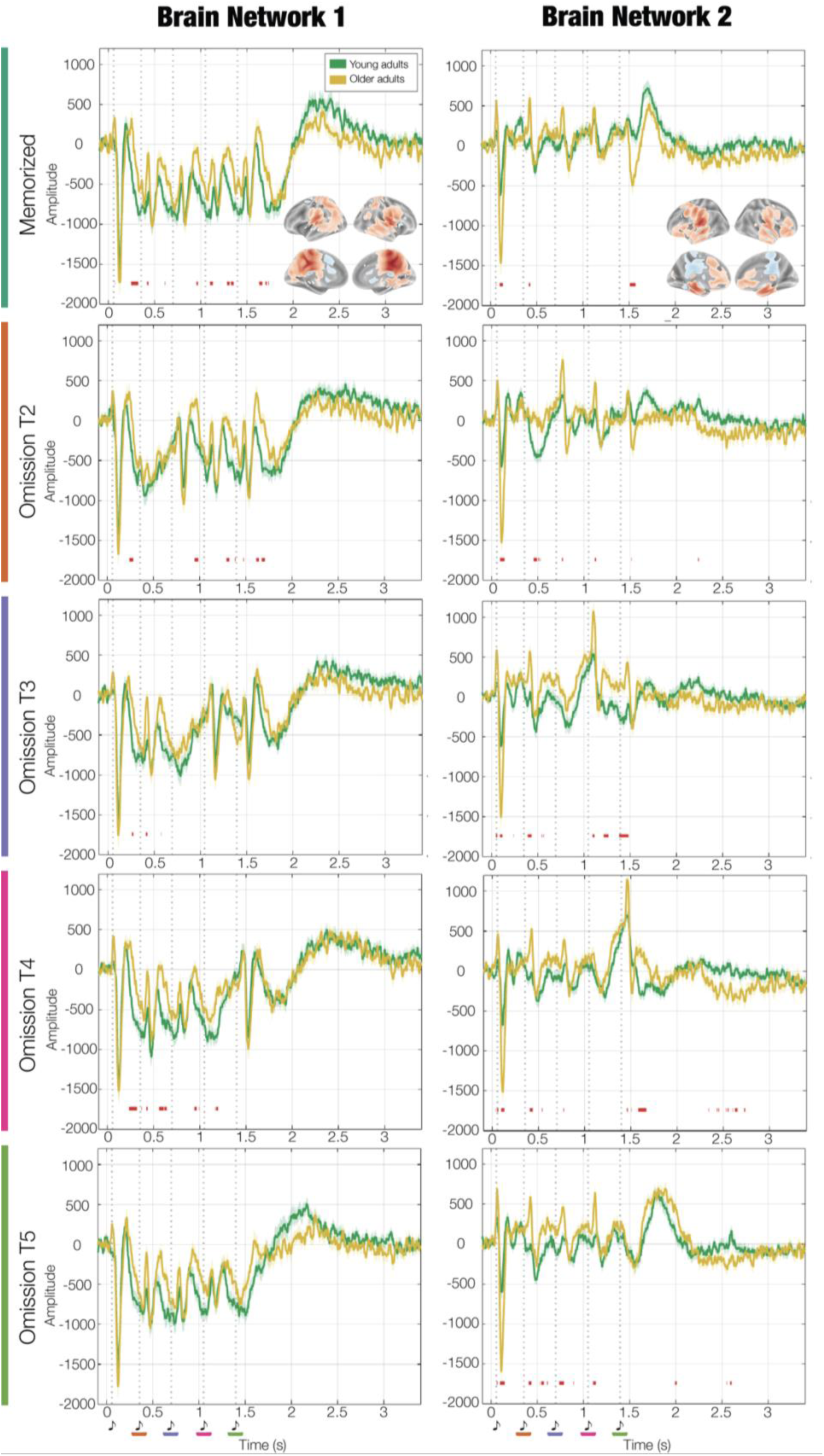
BROAD-NESS component dynamics across participant groups and experimental conditions. Time series of the first two BROAD-NESS-derived components are shown separately for M sequences and O conditions T2–T5 in healthy young adults (green) and the combined older group (yellow). Columns correspond to brain networks 1 and 2, while rows represent the five experimental conditions. Shaded areas indicate the SEM across participants. Spatial activation patterns for each component are shown in the top row Red horizontal markers indicate time points at which the groups differed significantly within the corresponding condition, based on timewise two-sided Welch independent-samples t-tests with Benjamini–Hochberg FDR correction (α = .05). Component 3 time courses are shown in Supplementary *Figure S3*.

Component 2 showed more apparent differences between groups, with older adults exhibiting more pronounced positive peaks during the later tones and omission-related periods, particularly in the T3 and T4 conditions. Greater overlap was observed for T2 and T5. Overall, the dominant components showed similar general temporal patterns across groups, with differences primarily reflected in their amplitudes and condition-dependent modulation.

#### Group-specific BROAD-NESS decompositions

To examine whether the organisation of source-level activity differed between participant groups, BROAD-NESS was performed independently in healthy young adults and the combined older group **(*Figure 6*)**. Both decompositions showed a strongly concentrated explained-variance structure, although the distribution of variance across the leading components differed between groups. Time series for Components 4–6 are provided in Supplementary *Figure S2*.

**Figure 6.**
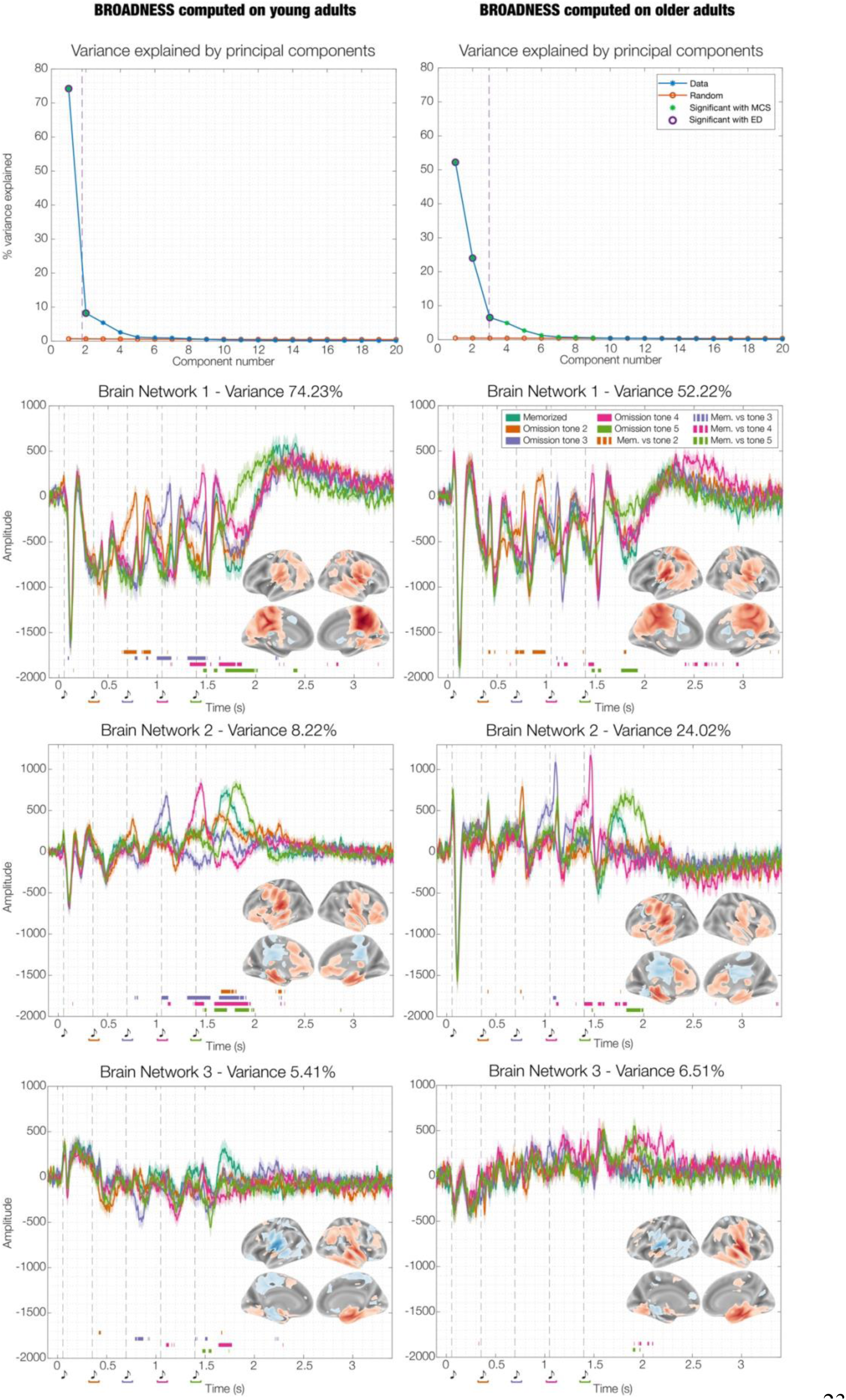
BROAD-NESS component decomposition in healthy young and older adults. BROAD-NESS results are shown separately for healthy young adults (left) and the combined older group (right). Top panels display the percentage of variance explained across principal components, together with component dimensionality estimated using Monte Carlo simulations (MCS) and effective dimensionality (ED). The time series and corresponding spatial activation patterns of the first three components are shown below for M and O conditions (T2–T5), with shaded areas representing the SEM across participants. Coloured horizontal markers indicate significant differences between the M and individual O conditions. The percentage of variance explained by each component is indicated above the corresponding time series.

In healthy young adults, Component 1 accounted for 74.23% of the variance, whereas Components 2 and 3 explained 8.22% and 5.41%, respectively. Component 1 showed pronounced responses throughout the auditory sequence and a spatial pattern dominated by bilateral auditory and temporal regions. Component 2 showed a temporal profile containing greater differentiation between M and O conditions, while Component 3 showed comparatively weaker condition-dependent modulation.

The combined older group showed a less strongly dominant variance structure. Component 1 accounted for 52.22% of the variance, while the contribution of Component 2 increased substantially to 24.02% and Component 3 accounted for 6.51%. The first component preserved a pronounced sequence-evoked temporal profile, while Component 2 showed sharper temporal modulation across conditions, with amplitudes of such modulations increasing as the omission placement progressed in the musical sequence.

Within-group comparisons revealed significant differences between M and O sequences across the dominant components in both groups, although their temporal distribution and extent varied (*Figure 6,* ***Tables 4–5***).

**Table 4.** Temporal differences between previously memorised and omission conditions across the first three BROAD-NESS components in the healthy young adult sample (n = 49).

| **Component (variance)** | **Contrast** | **Significant samples; runs** | **Sustained intervals (≥40 ms)** | **Direction in longest run** | **Peak t (df)** | **Raw p** | **BH q** |
|---|---|---|---|---|---|---|---|
| PC1 (74.23%) | M − T2 | 64; 8 | *0.660–0.792 s (34 samples)*<br>0.860–0.936 s (20 samples) | M < *O* | -7.86 (48) | 3.64×10<sup>-10</sup> | 2.43×10<sup>-7</sup> |
| PC1 (74.23%) | M − T3 | 118; 12 | 0.996–1.144 s (38 samples)<br>*1.308–1.492 s (47 samples)* | M < *O* | -5.24 (48) | 3.55×10<sup>-6</sup> | 1.48×10<sup>-4</sup> |
| PC1 (74.23%) | M − T4 | 120; 12 | 1.332–1.496 s (42 samples)<br>*1.628–1.796 s (43 samples)*<br>1.812–1.860 s (13 samples) | M < *O* | -5.72 (48) | 6.71×10<sup>-7</sup> | 1.90×10<sup>-5</sup> |
| PC1 (74.23%) | M − T5 | 116; 9 | 1.468–1.504 s (10 samples)<br>1.576–1.612 s (10 samples)<br>*1.692–1.988 s (75 samples)*<br>2.384–2.424 s (11 samples) | M < *O* | -7.01 (48) | 7.01×10<sup>-9</sup> | 3.38×10<sup>-6</sup> |
| PC2 (8.22%) | M − T2 | 54; 10 | *1.652–1.748 s (25 samples)*<br>2.232–2.268 s (10 samples) | *M* > O | 5.38 (48) | 2.20×10<sup>-6</sup> | 0.002 |
| PC2 (8.22%) | M − T3 | 163; 16 | 1.048–1.116 s (18 samples)<br>*1.308–1.544 s (60 samples)*<br>1.632–1.836 s (52 samples)<br>1.844–1.884 s (11 samples) | *M* > O | 5.67 (48) | 8.05×10<sup>-7</sup> | 8.76×10<sup>-5</sup> |
| PC2 (8.22%) | M − T4 | 134; 9 | 1.384–1.480 s (25 samples)<br>*1.584–1.928 s (87 samples)* | *M* > O | 8.59 (48) | 2.87×10<sup>-11</sup> | 1.53×10<sup>-8</sup> |
| PC2 (8.22%) | M − T5 | 93; 11 | 1.584–1.712 s (33 samples)<br>*1.792–1.936 s (37 samples)* | *M* < O | -5.59 (48) | 1.06×10<sup>-6</sup> | 6.15×10<sup>-4</sup> |
| PC3 (5.41%) | M − T2 | 11; 4 | None ≥40 ms | *M* > O | 5.44 (48) | 1.77×10<sup>-6</sup> | 0.002 |
| PC3 (5.41%) | M − T3 | 43; 10 | 0.816–0.872 s (15 samples) | *M* > O | 4.83 (48) | 1.46×10<sup>-5</sup> | 0.004 |
| PC3 (5.41%) | M − T4 | 54; 10 | 1.636–1.772 s (35 samples) | *M* > O | 5.26 (48) | 3.26×10<sup>-6</sup> | 9.06×10<sup>-4</sup> |
| PC3 (5.41%) | M − T5 | 20; 4 | None ≥40 ms | *M* > O | 4.36 (48) | 6.94×10<sup>-5</sup> | 0.012 |

*Note.* Paired, two-sided t-tests compared the memorised (M) condition with each O condition (T2–T5) at each time point. p values were adjusted using the Benjamini–Hochberg false discovery rate procedure separately for each component–contrast series across 876 time points (q < .05). The table reports the number of significant time points and contiguous runs, significant intervals lasting ≥40 ms, the direction of the difference in the longest run, and the peak t statistic, degrees of freedom, raw p value and adjusted q value. The ≥40-ms criterion was used for descriptive summarisation; contrasts without an interval of this duration are denoted “None ≥40 ms”.

**Table 5.** Temporal differences between previously memorised and omission conditions across the first three BROAD-NESS components in the older adult sample (n = 35).

| **Component (variance)** | **Contrast** | **Significant samples; runs** | **Sustained intervals (≥40 ms)** | **Direction in longest run** | **Peak t (df)** | **Raw p** | **BH q** |
|---|---|---|---|---|---|---|---|
| PC1 (52.22%) | M − T2 | 89; 14 | 0.684–0.720 s (10 samples)<br>0.728–0.776 s (13 samples)<br>*0.860–0.992 s (34 samples)* | M < *O* | -5.09 (34) | 1.33×10<sup>-5</sup> | 0.001 |
| PC1 (52.22%) | M − T3 | 5; 2 | None ≥40 ms | M < *O* | -4.60 (34) | 5.70×10<sup>-5</sup> | 0.031 |
| PC1 (52.22%) | M − T4 | 82; 21 | 1.180–1.216 s (10 samples)<br>*1.428–1.484 s (15 samples)* | M < *O* | -6.38 (34) | 2.75×10<sup>-7</sup> | 1.80×10<sup>-4</sup> |
| PC1 (52.22%) | M − T5 | 63; 5 | *1.760–1.928 s (43 samples)* | M < *O* | -6.15 (34) | 5.44×10<sup>-7</sup> | 4.77×10<sup>-4</sup> |
| PC2 (24.02%) | M − T2 | 10; 4 | None ≥40 ms | M < *O* | -4.57 (34) | 6.14×10<sup>-5</sup> | 0.022 |
| PC2 (24.02%) | M − T3 | 12; 3 | None ≥40 ms | M < *O* | -6.51 (34) | 1.91×10<sup>-7</sup> | 9.24×10<sup>-5</sup> |
| PC2 (24.02%) | M − T4 | 79; 12 | *1.396–1.480 s (22 samples)*<br>1.536–1.572 s (10 samples)<br>1.788–1.828 s (11 samples) | M < *O* | -8.26 (34) | 1.22×10<sup>-9</sup> | 1.07×10<sup>-6</sup> |
| PC2 (24.02%) | M − T5 | 49; 5 | *1.824–1.968 s (37 samples)* | M < *O* | -5.03 (34) | 1.56×10<sup>-5</sup> | 0.004 |
| PC3 (6.51%) | M − T2 | 0; 0 | None ≥40 ms | — | — | — | — |
| PC3 (6.51%) | M − T3 | 0; 0 | None ≥40 ms | — | — | — | — |
| PC3 (6.51%) | M − T4 | 21; 8 | None ≥40 ms | M < *O* | -4.76 (34) | 3.54×10<sup>-5</sup> | 0.011 |
| PC3 (6.51%) | M − T5 | 10; 2 | None ≥40 ms | M < *O* | -6.43 (34) | 2.38×10<sup>-7</sup> | 2.09×10<sup>-4</sup> |

*Note.* Paired, two-sided t-tests compared the memorised (M) condition with each O condition (T2–T5) at each time point. p values were adjusted using the Benjamini–Hochberg false discovery rate procedure separately for each component–contrast series across 876 time points (q < .05). The table reports the number of significant time points and contiguous runs, significant intervals lasting ≥40 ms, the direction of the difference in the longest run, and the peak t statistic, degrees of freedom, raw p value and adjusted q value. The ≥40-ms criterion was used for descriptive summarisation; contrasts without an interval of this duration are denoted “None ≥40 ms”.

In young adults, Component 1 showed significant differences across all O conditions, with greater amplitudes for O sequences during the longest significant intervals. These differences were particularly sustained for T3–T5, with the longest continuous interval observed for T5 (1.692–1.988 s). Component 2 also differentiated all O conditions, showing greater amplitudes for M sequences in T2–T4 and the opposite pattern for T5. The strongest effect occurred for T4, *t*(48) = 8.59, BH-adjusted *q* = 1.53 × 10⁻⁸. Component 3 showed fewer and generally shorter significant differences.

In older adults, Component 1 similarly differentiated M and O sequences across all conditions, although significant differences were particularly brief for T3. Component 2 showed more pronounced temporal modulation for later omissions, with sustained differences for T4 (1.396–1.480 s) and T5 (1.824–1.968 s), both characterised by greater amplitudes for O sequences. Component 3 showed significant differences only for T4 and T5, without sustained intervals exceeding 40 ms.

Overall, both groups showed omission-related differences in the temporal expression of dominant components, alongside distinct distributions of explained variance. While Component 1 accounted for a greater proportion of variance in young adults, Component 2 contributed more prominently in older adults.

#### Eigenspectrum

To assess whether differences in BROAD-NESS component structure were influenced by participant group rather than unequal sample size, eigenspectra were compared using sample-size-matched analyses **(*Figure 7*)**. When healthy young and healthy older adults were matched at n = 25, both groups showed a strongly concentrated variance structure, with the greatest proportion of variance accounted for by the first components. Effective dimensionality (ED) was lower in healthy young adults (ED = 2.08) than in healthy older adults (ED = 2.84), indicating that variance was distributed across a broader set of components in the older group. The corresponding Monte Carlo simulation (MCS) estimates were 8.93 and 10.00 components, respectively.

**Figure 7.**
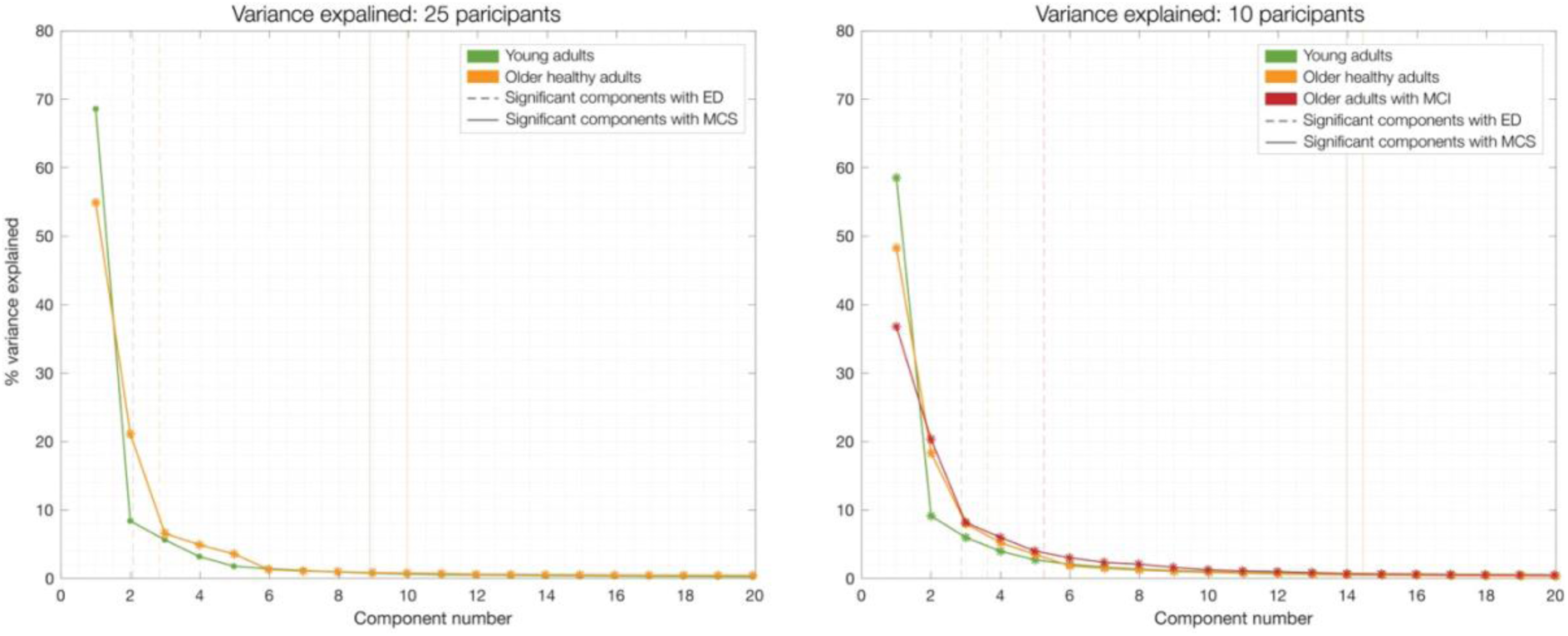
Explained variance of BROAD-NESS components across participant groups and sample sizes. Scree plots show the percentage of variance explained by successive BROAD-NESS components. ***Left:*** Comparison between healthy young (green) and healthy older adults (orange), matched at *n* = 25. For healthy young adults, 100 random subsamples of 25 participants were drawn and BROAD-NESS was recomputed, with explained variance averaged across iterations. ***Right:*** Comparison across healthy young adults (green), healthy older adults (orange), and older adults with MoCA scores consistent with possible mild cognitive impairment (MCI; red), matched at *n* = 10. For the healthy young and healthy older groups, 100 random subsamples of 10 participants were analysed and explained variance was averaged across iterations. Vertical dashed and solid lines indicate component dimensionality estimated using effective dimensionality (ED) and Monte Carlo simulation (MCS) criteria, respectively.

When all three groups were compared at n = 10, ED increased in both cognitively healthy groups, reaching 2.88 in healthy young adults and 3.62 in older adults scoring above the MoCA cut-off. The MCS estimates similarly increased to 13.98 and 14.43 components, respectively. The subgroup of older adults scoring below the MoCA cut-off showed the highest effective dimensionality (ED = 5.23), indicating a broader distribution of explained variance across components than observed in either comparison group at the same sample size.

Overall, the sample-size-matched analyses showed a progressive increase in effective dimensionality from healthy young adults to older adults scoring above the MoCA cut-off and, most prominently, to those scoring below the cut-off. The increase in ED observed when reducing the comparison-group sample sizes from 25 to 10 also indicates that estimates of component dimensionality were sensitive to sample size. Nevertheless, the higher ED observed in the lower-MoCA subgroup suggests that its broader variance distribution was not solely attributable to the smaller number of participants.

## Discussion

The present study investigated how ageing influences the large-scale organisation of brain activity during auditory recognition and omission processing. By applying BROAD-NESS to MEG data, we characterised the dimensional structure, spatial distribution and temporal expression of dominant whole-brain activity patterns in young and older adults. In both age groups, a small number of components accounted for most of the explained variance, consistent with the proposal that cognition relies on low-dimensional neural organisation (Bonneti et al., 2026). However, ageing was associated with a redistribution of explained variance across the dominant components, alongside differences in their temporal expression, despite no statistically significant age-group differences in behavioural performance. These findings suggest that low-dimensional organisation remains evident across age groups, while the relative contributions and expression of its dominant activity patterns change with ageing.

The distribution of explained variance across the dominant components differed between age groups. In younger adults, the first component accounted for approximately 74% of the variance, compared with 52% in the combined older group, while the contribution of the second component increased from approximately 8% to 24%. Thus, although whole-brain activity remained predominantly low-dimensional in both groups, its variance was more strongly concentrated within a single dominant pattern in younger adults and more evenly distributed across components in older adults. Sample-size-matched analyses further supported this observation, revealing higher effective dimensionality in cognitively healthy older adults.

Our results can be examined in light of previous studies reporting reduced functional segregation with ageing. For example, Chan et al. (2014) showed that ageing is associated with reduced segregation between large-scale functional systems, particularly involving higher-order association networks. Similarly, Ng et al. (2016) reported reduced segregation between the default mode and executive control networks, while Malagurski et al. (2020) described age-related reconfiguration of functional network organisation. These studies examined connectivity within and between functional networks, whereas BROAD-NESS characterises the covariance structure of whole-brain activity. The methods therefore capture different aspects of brain organisation, but both point towards age-related changes in distributed neural activity. Importantly, a broader distribution of explained variance does not directly imply reduced functional segregation. Rather, our findings provide a complementary perspective, suggesting that the age-related reorganisation of large-scale brain activity may also involve a reduced dominance of the principal activity pattern and greater relative contributions from additional latent processes.

Recent frequency-resolved investigations provide complementary evidence for age-related reorganisation of whole-brain activity. Malvaso et al. (2026) identified age-related differences in the prominence and spatial organisation of frequency-specific networks during auditory recognition and resting state. Similarly, Kudriavtsev et al. (2026) reported changes in the spectral prominence and spatial expression of resting-state networks with ageing. Together with the present findings, these observations suggest that ageing reshapes the relative contributions and organisation of large-scale neural activity patterns rather than simply disrupting their overall organisation, as observed across different analytical representations.

Beyond differences in explained variance, the spatial distribution of the dominant activity patterns provides further insight into the neural systems potentially contributing to auditory recognition and their reorganisation with ageing. The first component showed prominent bilateral auditory and temporal contributions, extending to the medial cingulate cortex. While auditory regions are central to processing the acoustic and temporal properties of musical sequences (Zatorre et al., 2007), medial cingulate regions have been implicated in performance monitoring, cognitive control and the evaluation of unexpected outcomes (Nee et al., 2011; Shackman et al., 2011). Their joint involvement may therefore reflect the contribution of auditory processing and higher-order monitoring mechanisms to the recognition of M sequences. The second component showed a more distributed configuration, extending across temporal, frontal and posterior regions. Music perception and recognition require the integration of auditory analysis, memory and the processing of musical structure (Koelsch, 2011). Consistent with these demands, previous studies have implicated hippocampal, temporal and frontal regions in musical memory retrieval and the maintenance of auditory representations (Kumar et al., 2016; Watanabe et al., 2008). The broader spatial organisation of the second component may therefore reflect processes involved in evaluating incoming auditory information against M sequences. Previous MEG studies have identified distributed neural activity and functional connectivity during musical recognition (Bonetti, Brattico, et al., 2024), while investigations of auditory memory have implicated auditory, temporal, hippocampal and cingulate regions in recognition and memory-related processing (Fernández-Rubio, Brattico, et al., 2026; Serra et al., 2025). Further supporting this interpretation, Bonetti and colleagues (2025) identified two partly overlapping components during auditory sequence recognition, distinguishing an auditory–medial cingulate pattern from a more distributed configuration involving hippocampal, anterior cingulate, insular and prefrontal regions, with the latter showing greater sensitivity to experimental conditions. Together, these findings suggest that auditory recognition may engage spatially overlapping latent processes contributing differently to sensory processing and memory-based evaluation.

The increased contribution of the second component in older adults may reflect age-related changes in the relative recruitment of distributed neural processes supporting auditory recognition. Previous studies have reported altered neural recruitment with ageing, including during musical sequence recognition (Bonetti, Fernández-Rubio, Lumaca, et al., 2024). Such changes can be considered in relation to models such as PASA, which describes a shift from posterior to anterior neural recruitment with ageing (Davis et al., 2008), and HAROLD, which proposes reduced hemispheric asymmetry in prefrontal activity in older adults (Cabeza, 2002). Although our findings do not directly demonstrate either a posterior–anterior shift or reduced hemispheric lateralisation, they suggest that age-related functional reorganisation may also be expressed through changes in the relative contributions of distributed whole-brain activity patterns. Whether these changes reflect compensatory recruitment supporting preserved cognitive performance, or other forms of neural reorganisation, remains to be established (Cabeza et al., 2018).

The temporal expression of the dominant activity patterns provides further insight into their functional involvement in auditory recognition and omission processing. Across the whole-sample decomposition, the first component exhibited pronounced responses to successive tones and sustained differences between M and O sequences, indicating sensitivity to changes in the expected temporal structure of the melodies. The second component showed greater condition-dependent modulation, potentially reflecting processes involved in evaluating incoming information against memorised representations. This interpretation is consistent with our previous work, which showed that the temporal expression of neural activity varied systematically when participants recognised memorised versus novel sequences (Bonetti, Fernández-Rubio, Carlomagno, et al., 2024) Projecting the shared spatial components onto younger and older adults revealed broadly similar temporal profiles, alongside differences in their amplitudes and condition-dependent expression. Group-specific decompositions further showed omission-related responses in both groups, although their temporal distribution varied. Younger adults generally exhibited more sustained condition-dependent modulation, whereas older adults showed less sustained differences for some omissions within the first component and pronounced responses to later omissions within the second. These findings can be considered in relation to neural dedifferentiation, which describes reduced selectivity of neural responses to different stimuli or cognitive conditions with ageing (Koen & Rugg, 2019; Lalwani et al., 2019). Although some omission-related responses were less sustained in older adults, the presence of condition-dependent activity in both groups suggests that sensitivity to omitted auditory events remains detectable with ageing. However, these findings do not directly establish whether neural representations become less distinct, as would be predicted by dedifferentiation accounts.

The condition-dependent temporal responses described above can be further interpreted in the context of predictive processing, given that omissions violate expectations generated from M auditory sequences. According to predictive processing accounts, perception relies on the continuous comparison of incoming sensory information with internally generated expectations, with violations eliciting prediction-error responses (Friston, 2005). Within a Bayesian framework, these expectations can be understood as prior beliefs that are continuously updated in response to sensory evidence. This perspective has also been applied to music perception and ageing, providing a theoretical framework for understanding how age-related changes in sensory processing and the weighting of prior expectations may influence auditory cognition (Heng et al., 2024). In the current study, because the paradigm omitted an expected tone rather than introducing an acoustic deviation, it reduced additional stimulus-driven activity and enabled responses to violated expectations to be examined against the context of previously memorised sequences (Bendixen et al., 2012).

Omissions may violate expectations at different levels. Wacongne and colleagues (2011), for example, showed that they can breach both local expectations about upcoming sounds and higher-order expectations about sequence structure, eliciting responses consistent with prediction errors at multiple processing levels. A related distinction between local sensory and global pattern violations was examined in a recent MEG study of ageing. Andersen et al. (Andersen et al., 2026) found enhanced early sensory responses but attenuated later responses associated with global pattern processing and attentional reorientation in older adults, while network recurrence was preserved across age groups. Ageing may therefore affect different levels of auditory prediction differently, with early sensory responses increasing while later responses to broader patterns become weaker. This distinction may help explain the different contributions of the two components observed here. The auditory and medial cingulate contributions of the first component may reflect the representation and monitoring of expected auditory events. The more distributed second component may instead contribute to evaluating incoming information against memory-based predictions. Its greater prominence in older adults, particularly during later omissions, raises the possibility that ageing changes the relative contribution of higher-order processes to predictive evaluation. Further investigation of the interactions between components could clarify how they contribute to different levels of auditory prediction.

Beyond the effects of ageing, an important question is whether the organisation of latent neural activity also varies with cognitive functioning. To explore this possibility, we conducted an additional analysis of the older participants based on their MoCA performance. Although these individuals had no reported clinical diagnosis of cognitive impairment at recruitment, a subgroup obtained scores consistent with possible MCI. In sample-size-matched analyses, this subgroup showed a broader distribution of explained variance and higher effective dimensionality than both younger adults and older adults scoring above the MoCA cut-off. These exploratory findings raise the possibility that changes in the organisation of dominant neural activity patterns may become more pronounced in individuals showing indications of cognitive decline.

Previous studies have reported alterations in functional connectivity, neural dynamics and signal complexity in cognitive impairment and Alzheimer’s disease, consistent with broader neurophysiological evidence concerning healthy and pathological ageing (Fernández-Rubio et al., 2025). Using resting-state fMRI, Brier and colleagues (2012) found reduced connectivity within several large-scale networks, including the default mode network, even at very mild stages of impairment. With increasing disease severity, changes also emerged in connectivity between networks, although within-network connectivity in the salience network transiently increased at earlier stages. Studies of neural complexity have similarly identified alterations. Li and colleagues (2018) reported reduced resting-state signal complexity in Alzheimer’s disease using multiscale entropy, particularly within default mode, frontoparietal and attention networks. Using MEG, Echegoyen et al. (2020), found changes in permutation entropy and statistical complexity in individuals with MCI and Alzheimer’s disease. Broadband complexity was reduced, but patterns differed across frequency bands, including increased complexity in the alpha band.

Together, these studies indicate that cognitive impairment may be associated with alterations in both the coordination and temporal complexity of neural activity. Although neural entropy and PCA-derived effective dimensionality quantify different properties, they may offer complementary perspectives on changes in the organisation of brain activity. In this context, the higher effective dimensionality observed in the lower-MoCA subgroup may reflect a broader redistribution of variance across dominant activity patterns. However, given the exploratory nature of this analysis and the absence of a clinical diagnosis of MCI, this interpretation should be considered preliminary.

A few methodological considerations should be acknowledged. BROAD-NESS provides a data-driven approach to characterising whole-brain activity, allowing the identification of dominant neural components and their spatiotemporal expression without relying on predefined anatomical regions or networks. Although this approach has proven valuable in uncovering distributed neural processes, its reliance on PCA, which identifies linear, orthogonal patterns of covariance, may limit its ability to capture the full complexity of interactions between neural processes. The combination of whole-sample and group-specific decompositions provided complementary perspectives on the organisation of brain activity across age groups. The whole-sample decomposition established a common spatial reference, allowing the temporal expression of the same components to be examined in younger and older adults. In contrast, group-specific decompositions enabled the characterisation of spatial patterns and explained-variance distributions of each group. Because independently estimated PCA components are not necessarily spatially homologous, direct comparisons of their individual properties require caution. Nevertheless, combining these approaches allowed us to characterise both shared features and age-related differences in the low-dimensional organisation of whole-brain activity. The present findings also provide an initial test of predictions about ageing derived from the Low-Dimensional Hypothesis framework, particularly the prediction that ageing may alter the organisation of latent neural processes (Bonneti et al., 2026). However, the study did not directly examine interactions between these processes. Future research could investigate their temporal coordination using recurrence quantification analysis (Christensen et al., 2026; Marwan et al., 2007; Rosso et al., 2021) or other methods and examine how these interactions relate to cognition and change with age.

Overall, the present study suggests that ageing preserves the predominantly low-dimensional organisation of whole-brain activity while altering the relative contributions and spatiotemporal expression of its constituent latent processes. Omission-related responses remained detectable across age groups, although their temporal expression varied across components and experimental conditions. These findings extend current understanding of age-related neural reorganisation by showing how changes in latent activity are expressed during auditory recognition and the processing of omitted events. Further investigation of the interactions between latent processes may clarify how these changes relate to predictive processing and the maintenance of cognitive function.

## Data availability

Please, find the codes used for the analyses reported in this study at the following link:

Additional relevant in-house-built codes can be found at the following link: (LBPD, https://github.com/leonardob92/LBPD-1.0.git).

The multimodal neuroimaging data related to the experiment is available upon reasonable request.

## Acknowledgements

The Center for Music in the Brain (MIB) is funded by the Danish National Research Foundation (project number DNRF117).

ES is supported by the Luxembourg National Research Fund (FNR) (17906488).

LB is supported by Carlsberg Foundation (CF20-0239), Lundbeck Foundation (Talent Prize 2022), MIB Linacre College of the University of Oxford (Lucy Halsall fund), and the Nordic Mensa Fund.

MLK is supported by MIB and Centre for Eudaimonia and Human Flourishing, which is funded by the Pettit and Carlsberg Foundations.

MR is supported by the Center for Music in the Brain (MIB) and the Nordic Mensa Fund.

## Author contributions

ES, LB, GFR and MR conceived the hypotheses.

ES, GFR and LB designed the study and the manuscript.

ES, LB, MLK and PV recruited the resources for the experiment and writing up the manuscript.

ES, LB, LF, ERO, MHA and MK collected the data.

ES and LB performed pre-processing and statistical analysis.

ES, LB, GFR, PV, MR provided essential help to interpret and frame the results within the neuroscientific literature.

ES and LB wrote the first draft of the manuscript. ES and LB prepared the figures.

ES, LB, LF, MHA, GFR, MR and PV edited the manuscript.

All the authors contributed to and approved the final version of the manuscript.

## Competing interests’ statement

The authors declare no competing interests.

## Funding

The Center for Music in the Brain (MIB) is funded by the Danish National Research Foundation (project number DNRF117). ES is supported by the Luxembourg National Research Fund (FNR) (17906488). LB is supported by Carlsberg Foundation (CF20-0239), Lundbeck Foundation (Talent Prize 2022), MIB Linacre College of the University of Oxford (Lucy Halsall fund), and the Nordic Mensa Fund. MLK is supported by MIB and Centre for Eudaimonia and Human Flourishing, which is funded by the Pettit and Carlsberg Foundations. MR is supported by the Center for Music in the Brain (MIB) and the Nordic Mensa Fund.

## SUPPLEMENTARY FIGURES

**Figure S1.**
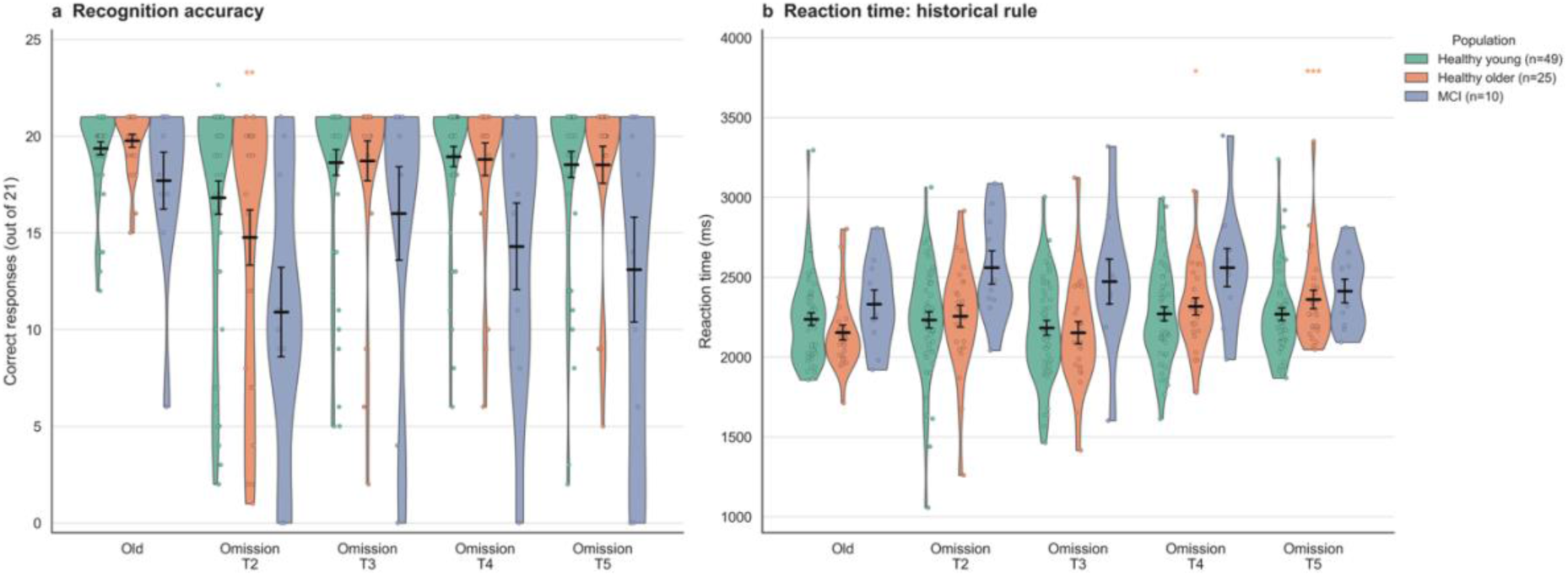
Behavioural results with healthy older adults and participants with mild cognitive impairment (MCI) shown separately. (a) Recognition accuracy (number correct out of 21) and (b) reaction time (ms) across M and O conditions at tone positions T2–T5. Violin plots show the distributions for healthy young adults, healthy older adults, and participants with MCI; individual points represent participants, and black markers show group means with standard errors.

**Figure S2.**
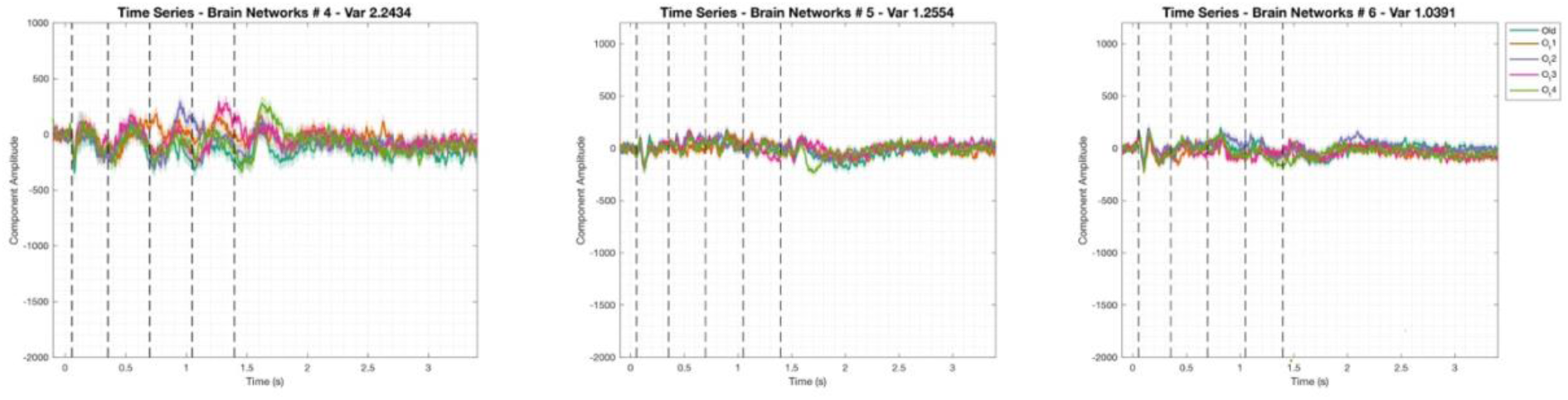
BROAD-NESS-derived components 4–6 across the full sample. Time series for brain networks 4, 5 and 6 are shown across the M condition and O conditions T2–T5. The variance explained is indicated for each component. Coloured waveforms represent the five conditions, and vertical dashed lines indicate the onset of each tone.

**Figure S3.**
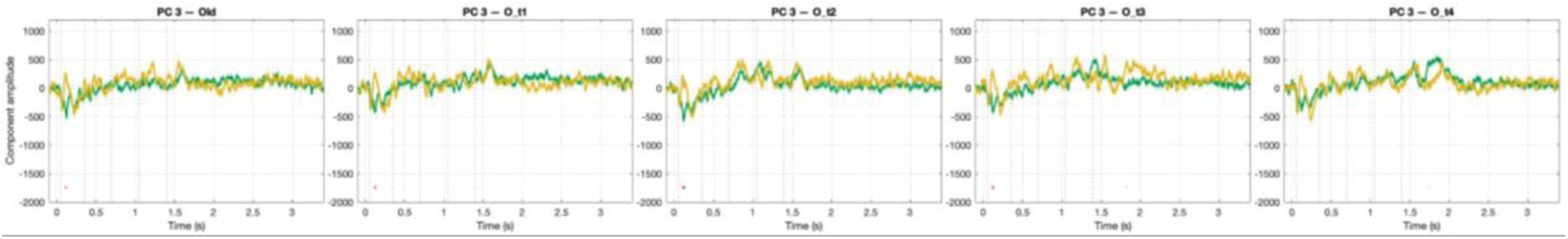
BROAD-NESS component 3 dynamics across participant groups and experimental conditions. Time series of the third BROAD-NESS-derived component are shown separately for M sequences and omission conditions T2–T5 in healthy young adults (green) and the combined older group (yellow). Panels correspond to the five experimental conditions: M and O at T2–5. Coloured horizontal markers indicate time points showing significant within-group differences between M and corresponding O condition.

## Notes

### Competing Interest Statement

The authors have declared no competing interest.

